# Predicting evolutionary shifts driven by demographic stochasticity

**DOI:** 10.64898/2026.12.14.773944

**Authors:** Jamie Nordio, Paul Tupper, Ben Ashby

## Abstract

Demographic stochasticity can systematically alter natural selection and hence evolutionary outcomes. However, predicting these evolutionary changes analytically remains challenging. Here, we use a linear noise approximation to a stochastic resident environment to obtain an expression for the conditional growth rate of a rare mutant, which we then use to analytically predict the direction and approximate magnitude of stochastic shifts in evolutionary singular strategies. The predicted shift comprises a first-moment contribution associated with the displacement of the stationary resident population mean from its deterministic ecological equilibrium, and a second-moment contribution associated with the interaction between the covariance of the resident fluctuations and the curvature of the mutant growth rate. These contributions can either reinforce or oppose each other, so the magnitude of stochastic fluctuations alone does not determine the direction of the evolutionary response. We demonstrate our method using a consumer–resource model, showing how and why demographic stochasticity can predictably shift selection towards lower or higher consumption rates, with larger departures from the deterministic model at smaller population sizes. Numerical estimates of stochastic singular strategies show strong agreement with the predicted direction and magnitude of these shifts across a broad range of parameters, while stochastic evolutionary simulations support their predicted dependence on population size and the slope of the deterministic selection gradient.

## Introduction

Biological systems are inherently stochastic. For example, births, deaths, and mutations all involve an element of chance. Stochasticity in evolutionary biology is often associated with genetic drift, which is typically stronger in populations with smaller effective population sizes. However, theoretical research has shown that demographic stochasticity, arising from random individual birth and death events, can also systematically alter selection in predictable ways (Read and Keeling 2007; Constable et al. 2016; Parsons et al. 2018; DeLong and Cressler 2023; Bhat and Guttal 2025).

Notably, demographic stochasticity has been shown to reverse the direction of selection (Constable et al. 2016; Bhat and Guttal 2025). For example, costly public-good production can be favoured over cheating when producers support larger populations that are more resistant to invasion than populations of non-producers (Constable et al. 2016). Stochasticity can also break deterministic neutrality, driving pathogen evolution towards extreme acute or chronic infection strategies even when competing strains have the same basic reproduction number (Read and Keeling 2007). Beyond these direct effects on selection, stochasticity can also alter mutant fixation probabilities and the long-term distribution of evolving traits. For instance, it can favour lower pathogen transmission and, under a transmission-virulence trade-off, shift the mode of the virulence distribution below the deterministic prediction (Parsons et al. 2018). Stochasticity can also alter ecological population dynamics, causing evolution to approach different attractors from those predicted by deterministic models (DeLong and Cressler 2023). Together, these studies demonstrate that stochasticity can systematically alter selection and evolutionary outcomes, rather than simply generate variation around deterministic predictions.

Despite these advances, developing general analytical predictions for how demographic stochasticity alters selection and evolutionary outcomes remains challenging. Previous analytical approaches have, for example, examined how stochasticity affects mutant fixation probabilities (Parsons et al. 2018) and the strength and direction of noise-induced selection (Constable et al. 2016; Bhat and Guttal 2025). However, comparatively little attention has been given to using the statistical properties of stochastic ecological fluctuations to analytically predict shifts in evolutionary singular strategies. Crucially, the invasion fitness of a rare mutant depends on the ecological environment generated by the resident population (Geritz et al. 1998), which may fluctuate substantially due to demographic stochasticity. When mutant growth depends nonlinearly on ecological conditions, these fluctuations may systematically increase or decrease average mutant growth relative to that predicted at the deterministic equilibrium (Lion and Gandon 2022; Best and Ashby 2023). Predicting the evolutionary consequences of demographic stochasticity therefore requires an understanding of both the fluctuations in the resident environment and how mutant growth responds to them.

Here, we use a linear noise approximation (van Kampen 2007) to characterise demographic fluctuations around a stable deterministic ecological equilibrium. This allows us to combine approximations to the variance-covariance structure of the resident ecological dynamics and displacement of the stationary resident mean to derive a correction to the asymptotic growth exponent of a rare mutant. This correction captures both the effect of ecological variability on nonlinear mutant growth and the effect of a shift in the mean ecological environment. We use this correction to predict analytically the direction and approximate magnitude of shifts in evolutionary strategies relative to deterministic predictions. We illustrate our approach using a simple consumer–resource model and compare the analytical predictions with stochastic evolutionary simulations.

## Methods

### General deterministic framework

We consider the evolution of a continuous trait *z* in a population whose ecological dynamics are given by

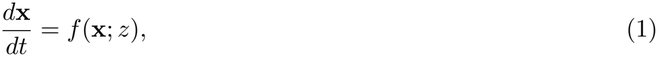

where the resident population converges to a non-trivial, locally asymptotically stable equilibrium **x**^*\**^(*z*) satisfying *f* (**x**^*\**^(*z*); *z*) = **0**. Following classical adaptive dynamics approaches (Geritz et al. 1998), we assume a separation of ecological and evolutionary timescales, such that the ecological dynamics reach equilibrium before the appearance of a new mutation. The dynamics of a rare mutant with trait value *z*_*m*_ are given by

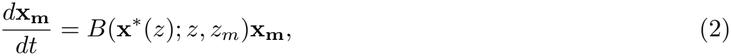

where the matrix *B*(**x**^*\**^(*z*); *z, z*_*m*_) describes the per-capita transitions between mutant classes in the environment determined by the resident population.

The mutant’s invasion fitness is defined as its long-term exponential growth rate in the resident environment (Geritz et al. 1998; Metz 2008; Lion and Gandon 2022),

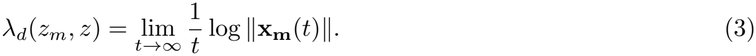

When this limit exists, *λ*_*d*_(*z*_*m*_, *z*) *>* 0 implies that the rare mutant can successfully invade the resident population. Mutations are assumed to be small, such that mutants are phenotypically similar to residents (*z*_*m*_ ≈ *z*). The selection gradient is then given by

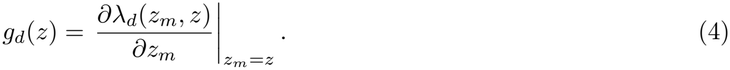

A singular strategy, 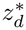, satisfies 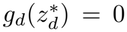 and therefore denotes a potential endpoint of evolution. A singular strategy is said to be evolutionarily stable if sufficiently similar mutants cannot invade a resident population with trait 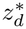. In other words, the singular strategy must be a local fitness maximum, which typically requires

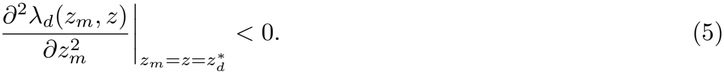

A singular strategy is said to be convergence stable if selection drives nearby resident traits towards 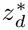, with sufficient condition 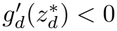. A continuously stable strategy (CSS) is both evolutionarily and convergence stable (Geritz et al. 1998).

### Demographic stochasticity

To incorporate demographic stochasticity, we model the resident population as a continuous-time Markov process and use a diffusion approximation (Allen 2010; Boland et al. 2008; Constable et al. 2016). The deterministic ecological dynamics are therefore replaced by an Itô stochastic differential equation given by

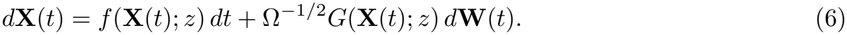

Here, **X**(*t*) denotes the ecological state of the resident population density, Ω is the system-size parameter, **W**(*t*) is a vector of independent Brownian motions, and the matrix *G*(**X**(*t*); *z*) determines the magnitude of demographic fluctuations. We assume that the resident ecological environment is stationary and ergodic, with distribution *π*_*z*_. For the demographic population model, this represents a local approximation to the long-lived regime near **x**^*\**^(*z*) before extinction. Under the rare-mutant assumption, a mutant with trait *z*_*m*_ experiences this stochastic ecological environment without influencing it.

Conditional on the stochastic resident environment, the mutant dynamics, asymptotic mutant growth exponent *λ*_*s*_(*z*_*m*_, *z*), and associated conditional mutant growth gradient *g*_*s*_(*z*) are given by:

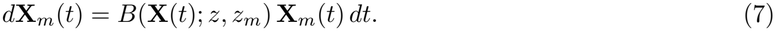

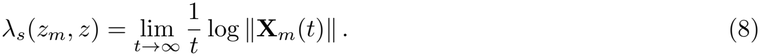

and

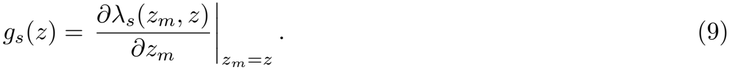

Here, we focus on the special case where the mutant invasion dynamics are described by a single state variable, such that equation (7) can be written as

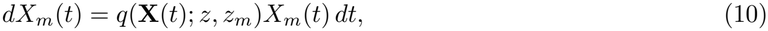

where *q*(**X**(*t*); *z, z*_*m*_) is the mutant per-capita growth rate in the stochastic environment generated by the resident population. Mutant growth is therefore deterministic but conditional on the resident trajectory, with demographic stochasticity influencing mutant growth through fluctuations in the resident population. This follows the stochastic growth rate construction given by Benaïm and Schreiber (2009). We ignore the direct effects of demographic stochasticity on mutant growth to isolate the effects of the stochastic environment from those of genetic drift or stochastic mutant extinction. For *X*_*m*_(0) *>* 0, integrating equation (10) expresses the logarithmic growth rate as a time average of *q*(**X**(*t*); *z, z*_*m*_). Under the stationary ergodic assumption, and assuming 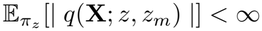, this gives

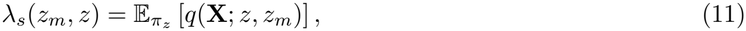

where **X** is distributed according to *π*_*z*_. The sign of *λ*_*s*_ determines asymptotic exponential growth or decay in this conditional linear mutant growth equation. It does not by itself determine establishment or fixation of a rare mutant in the full demographic population model. In particular, *λ*_*s*_(*z, z*) need not vanish, because the resident dynamics include demographic noise whereas the conditional mutant dynamics do not. We therefore interpret *λ*_*s*_ as a conditional growth exponent rather than strictly invasion fitness as it is classically defined (Metz 2008).

### Linear noise approximation (LNA)

To determine how demographic stochasticity modifies the conditional mutant growth exponent, we first approximate the fluctuations of the resident population around its deterministic ecological equilibrium using a linear noise approximation (LNA) (van Kampen 2007). The LNA provides a Gaussian approximation to these fluctuations whose stationary covariance can be determined from the local ecological dynamics and demographic noise structure. We also retain the next-order drift contribution to determine the displacement of the stationary mean from the deterministic equilibrium. We outline the main steps below; detailed derivations are provided in the *Supplementary Material*.

The Jacobian matrix evaluated at the deterministic equilibrium of the resident population is

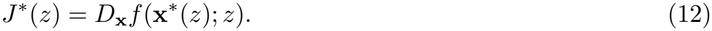

To study fluctuations around the deterministic equilibrium in the long-time limit, we write

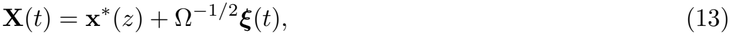

where ***ξ***(*t*) denotes the rescaled stochastic fluctuations about the deterministic equilibrium (van Kampen 2007). This decomposition does not assume that the stationary mean of **X**(*t*) coincides with **x**^*\**^(*z*), since

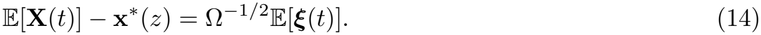

At stationarity, the resident dynamics satisfy E[*f* (**X**; *z*)] ≈ 0. Expanding the drift *f* component-wise to second order about **x**^*\**^(*z*) therefore gives

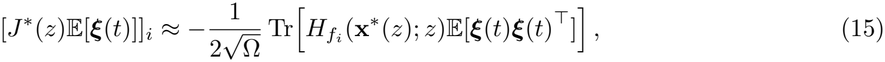

where 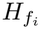 is the Hessian of the *i*th component of the resident drift with respect to the ecological variables. Thus, curvature in the resident drift couples the stationary mean displacement to the second moment of the rescaled fluctuations.

To approximate the second moment in equation (15), we substitute equation (13) into equation (6) and expand the drift *f* and diffusion *G* about **x**^*\**^(*z*). Retaining the leading-order terms yields the linear noise approximation (van Kampen 2007; Boland et al. 2008; Truman-Williams and Minas 2026)

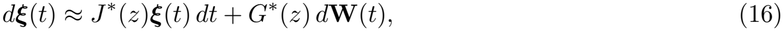

where *G*^*\**^(*z*) = *G*(**x**^*\**^(*z*); *z*). Assuming all the eigenvalues of *J* ^*\**^(*z*) have strictly negative real parts, the approximating Ornstein–Uhlenbeck process admits a stationary Gaussian distribution with zero mean. We denote its stationary covariance matrix by Σ(*z*). The second moment of the full rescaled fluctuations is then approximated by

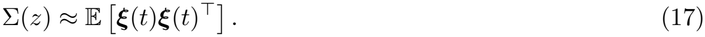

At stationarity, we apply Itô’s product rule to the outer product ***ξξ***^*⊤*^ of the approximating Ornstein– Uhlenbeck process and take expectations, so that Σ(*z*) satisfies the Lyapunov equation (Särkkä and Solin 2019)

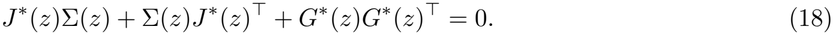

The first two terms of equation (18) represent deterministic damping, pulling the system towards the equilibrium, whereas the final term represents demographic noise which continuously generates variance. The covariance matrix Σ(*z*) therefore captures both the magnitude and structure of demographic fluctuations around the deterministic equilibrium. For example, when deterministic damping is weak (i.e., the eigenvalues are complex with small negative real parts), demographic noise can generate large-amplitude quasi-cycles, resulting in larger ecological fluctuations and therefore larger values of Σ(*z*).

Substituting this second moment approximation into equation (15), and defining

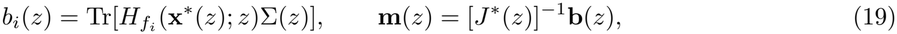

we obtain the mean displacement

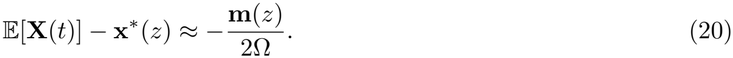

In the scalar mutant case, where the mutant growth is given by equation (11), expanding the mutant growth rate *q*(**X**; *z, z*_*m*_) about the deterministic equilibrium **x**^*\**^(*z*) gives

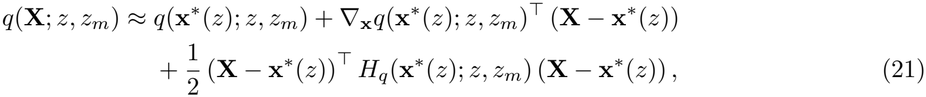

where *H*_*q*_ is the Hessian matrix of *q* with respect to the ecological variables. Taking expectations in equation (21) shows that the stochastic correction to the mutant growth exponent depends on both the covariance of the ecological fluctuations and the displacement of their mean from the deterministic equilibrium. Substituting the mean displacement (20) and the leading-order covariance matrix (17) into the expectation of equation (21) yields

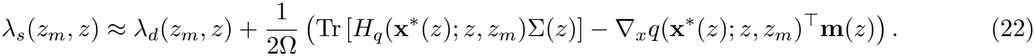

The stochastic correction comprises two contributions. The first term within the brackets depends on the Hessian of the mutant growth function, which measures the local curvature of mutant growth with respect to the ecological environment, with the covariance matrix, which describes the magnitude and structure of resident fluctuations. Together, they determine the direction and magnitude of the contribution from fluctuations. This term captures a Jensen effect. When mutant growth depends nonlinearly on the ecological environment, the growth rate evaluated at the mean environment generally differs from the mean growth rate across fluctuating environments (Ruel and Ayres 1999). The second term in the brackets combines the displacement of the stationary resident mean from the deterministic equilibrium with the gradient of mutant growth, which measures local sensitivity to changes in the ecological environment.

Demographic stochasticity is therefore expected to have its strongest evolutionary effects in smaller populations (smaller Ω), in systems where ecological fluctuations are large, and when the mean displacement is pronounced. However, the two contributions may reinforce or oppose one another, so larger ecological fluctuations or a greater mean displacement need not necessarily produce a larger net correction.

Differentiating equation (22) with respect to the mutant trait gives the conditional growth gradient

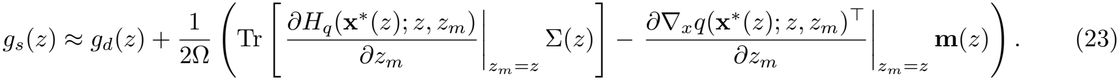

A stochastic singular strategy which satisfies 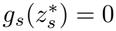 can be written as 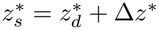 where Δ*z*^*\**^ is the deviation from the deterministic singular strategy. Applying a first-order Taylor expansion of 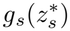 about 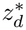 and using 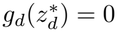 gives

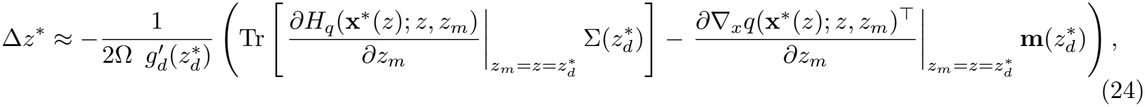

provided 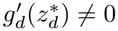. Equation (24) identifies the factors governing the stochastic shift in the singular strategy. The stochastic shift depends on how both the covariance-curvature and mean displacement contributions to conditional mutant growth vary with mutant phenotype. The magnitude of the shift generally increases in smaller populations (smaller Ω) and is amplified when the local slope of the deterministic selection gradient 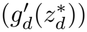 is small.

### Example: Consumer–Resource model

To illustrate how the statistical properties of demographic fluctuations can be used to predict shifts in evolutionary singular strategies, we consider a consumer–resource model in which selection acts on the consumer’s resource consumption rate *a*. The resource *R* is assumed to grow logistically, with intrinsic growth rate *r* and carrying capacity *K*. Consumers *C* exploit the resource according to functional response *F* (*R*; *a*), with conversion efficiency *e*.

We assume that natural selection acts on the consumption rate *a*, which increases resource uptake (and hence the growth rate of the consumer population) but also incurs a mortality cost through a trade-off *d*(*a*) = *d*_0_ + *ca*^2^ with a baseline death rate *d*_0_ and trade-off strength modifier *c >* 0. For example, herbivores (in this case, consumers) that spend more time foraging resources may have higher reproductive output, but may also increase their risk of death through predation (Houston et al. 1993). The ecological dynamics of this system are given by

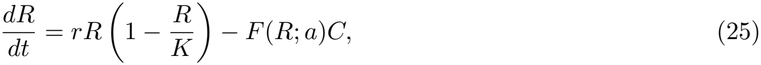

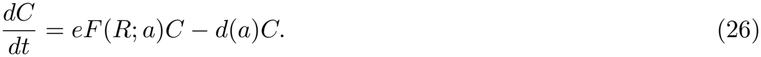

We assume a Holling type III functional response such that

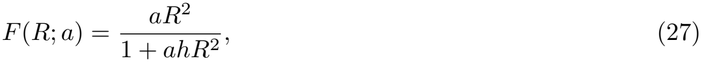

with handling time *h*. The functional response is therefore sigmoidal with respect to resource density, reflecting both saturation in consumption rates at high resource density and resource-switching behaviour at low resource density. The nonlinear functional response allows resource fluctuations to affect average mutant growth through the covariance–curvature contribution in equation (22). Demographic stochasticity can also alter the asymptotic mutant growth exponent through a displacement of the mean resource density from its deterministic equilibrium. The Holling type III response therefore allows us to examine both contributions to shifts in evolutionary singular strategies.

Using the diffusion approximation from equation (6) (see *Supplementary Material*), we obtain the corresponding system of stochastic differential equations

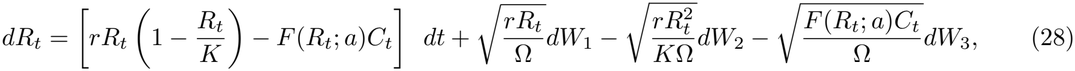

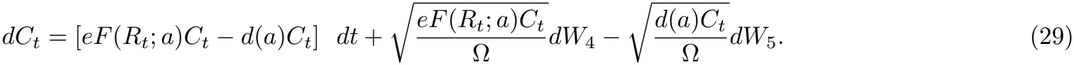

where Ω is the system size parameter (density-to-abundance scaling parameter), and *W*_1_, …, *W*_5_ are independent Brownian motions. The noise term in the *R*_*t*_ equation captures stochasticity from resource birth, density-dependent loss, and consumption; while the noise terms in the *C*_*t*_ equation capture stochasticity from consumer gain through consumption and consumer death. The factor Ω^*−*1*/*2^ implies that fluctuations are stronger at smaller system sizes and vanish in the large population limit, so that the deterministic dynamics are recovered as the mean-field dynamics when Ω → ∞.

We first calculate the deterministic singular strategy for *a* in the absence of any ecological fluctuations. We therefore restrict our deterministic analysis to the case where the coexistence equilibrium (*R*^*\**^(*a*), *C*^*\**^(*a*)) exists and is locally asymptotically stable (see *Supplementary Material*). Assuming a separation of ecological and evolutionary timescales, the deterministic invasion fitness of a rare mutant with consumption rate *a*_*m*_ is given by its per-capita growth rate

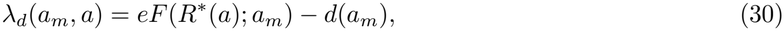

with selection gradient

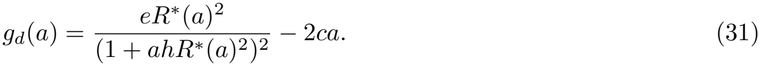

It can be shown that when a singular strategy 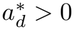 exists such that 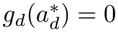, then it is unique and both convergence and evolutionarily stable (see *Supplementary Material*).

We obtain the following stochastic mutant growth exponent using equation (11)

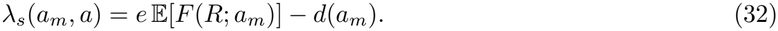

The leading-order approximations to the resource mean displacement and variance are

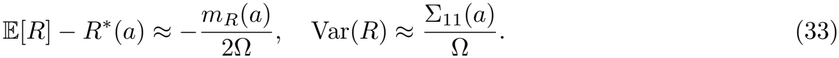

Here, *m*_*R*_(*a*) is the resource component of **m**(*a*) in (19), while Σ_11_(*a*)*/*Ω approximates the stationary resource variance. The explicit expression for *m*_*R*_(*a*) and the functional response derivatives are derived in the *Supplementary Material*. Applying the general linear noise approximation from equation (22) yields

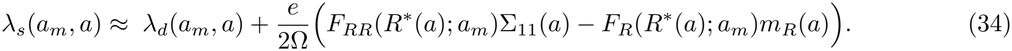

where *F*_*R*_ and *F*_*RR*_ are the first and second derivatives of the functional response with respect to *R*, respectively. The conditional mutant growth gradient is then approximated as

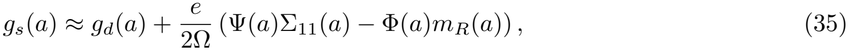

where

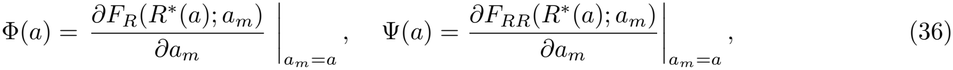

are defined for notational convenience. The first-order approximation for the shift Δ*a* in the stochastic singular strategy 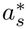 is then

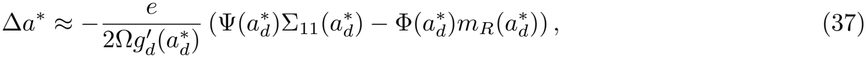

where 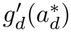 is the derivative of the deterministic selection gradient evaluated at the deterministic singular strategy.

equation (37) predicts that stochastically-driven shifts in the singular strategy will generally be larger in small populations (small Ω) and when deterministic selection provides only weak local convergence toward the singular strategy (small 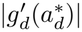), holding other quantities fixed. The stochastic correction comprises two contributions. The term 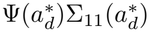 captures the effect of resource variability, where 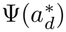 measures how rapidly the Jensen effect generated by the nonlinear functional response changes with the consumption rate. This contribution is larger in magnitude when ecological fluctuations are relatively large 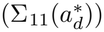 or when 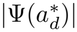 is large. The term 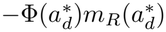 captures how a stochastic displacement of mean resource density changes the marginal benefit of increasing the consumption rate. These contributions may reinforce or oppose one another, so greater resource variability need not produce a larger net shift. Since 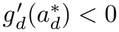 in this system (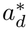 is convergence stable), the sign of their sum determines whether demographic stochasticity pushes the singular strategy toward higher or lower consumption rates. These predictions apply while ecological fluctuations and the resulting trait displacement remain sufficiently small for the local approximations to hold.

We test the LNA-predicted shift against the numerically derived stochastic singular strategy and stochastic evolutionary simulations (see *Supplementary Material* for a description of simulations and the calculation of the stochastic singular strategy). For the parameter sets shown in Figures 1–3, the LNA predicts a shift in the singular strategy towards lower consumption rates, in agreement with the stochastic evolutionary simulations. The LNA shift in Set 1 is entirely due to the first (covariance) term in equation (37) as the second (mean displacement) term is zero because 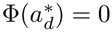, despite stochasticity altering the mean resource density. The LNA shift in Set 2 includes both mean and covariance effects, with the mean weakly opposing the covariance term. The simulations show larger reductions in the mean consumption rate at smaller system sizes, in agreement with the LNA prediction.

**Figure 1:**
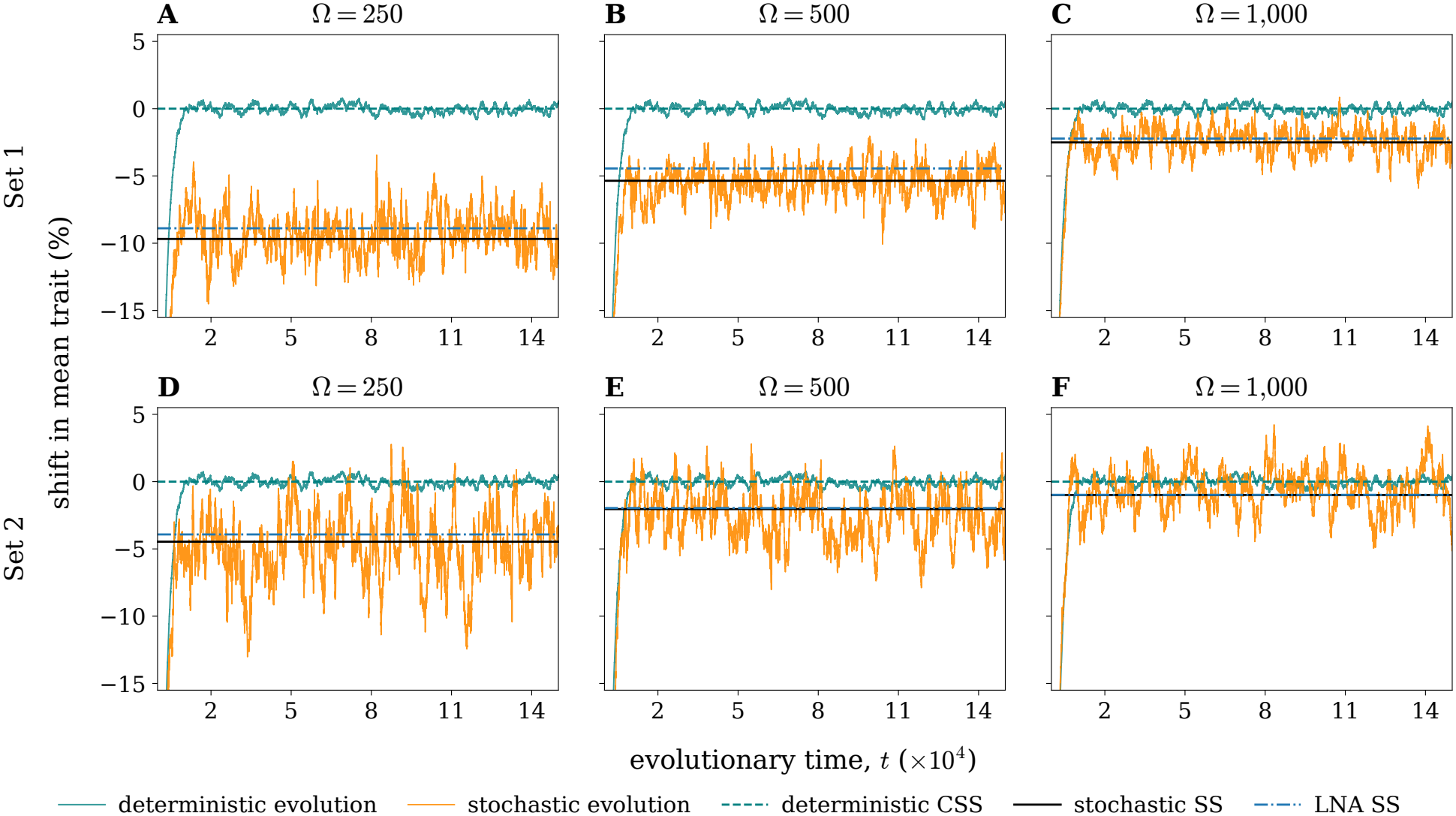
Evolutionary simulations of the consumer–resource model for different system sizes (Ω) and parameter sets in Table S2. Each panel shows the percentage shift in the population mean consumption rate relative to the deterministic singular strategy 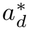, calculated as 100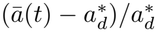, in the deterministic (solid teal) and stochastic (solid orange) formulations of the model. Horizontal lines show the numerically-calculated evolutionary singular strategies based on the deterministic selection gradient (dashed teal) and mutant growth gradient (solid black), and using the LNA prediction from equation (37) (dashed blue). See *Supplementary Material* for a description of the simulations, parameter values, and numerical methods for finding the evolutionary singular strategies.

**Figure 2:**
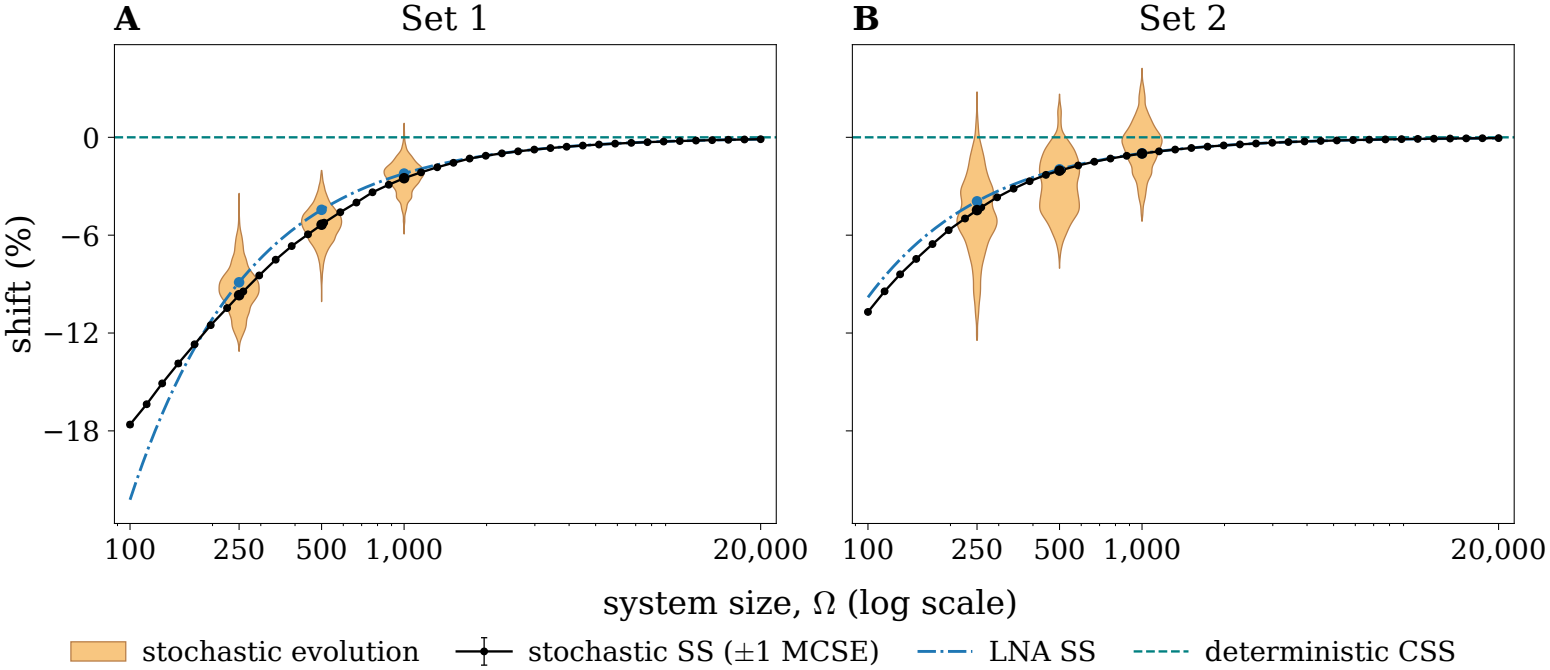
Percentage shift in the singular strategy for the consumption rate as a function of system size Ω in the two parameter sets described in Table S2. The shift is calculated as 100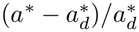, where 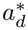 is the deterministic singular strategy. Black and blue markers correspond to the Ω-values used in simulations shown in Fig. 1. Violin plots at each black marker plot mean trait distributions over the last 60% of evolutionary time for a single simulation at that system size. The black curve gives the root of the conditional mutant growth gradient pooled over 24 resident trajectories at each of 43 system sizes. Error bars show an approximate Monte Carlo standard error of the estimated root.

We also confirmed that the steepness of the selection gradient at the deterministic singular strategy 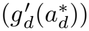 influences the size of the shift in equation (37), with shallower gradients leading to larger shifts (Fig. 3). We measured this effect by modifying the mortality rate trade-off to 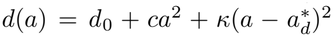 with trade-off curvature modifier *κ*. The parameter *κ* controls the slope of the deterministic selection gradient at the singular strategy without changing the singular strategy itself, the resident ecological dynamics at that strategy, or either of the stochastic correction terms in equation (37). This allows us to isolate the effect of the deterministic selection gradient slope on the predicted shift in the singular strategy. The LNA may overestimate or underestimate the magnitude of the shift, especially at smaller system sizes (Fig. 3A). This discrepancy may reflect both limitations of the approximation and differences between the evolutionary singular strategy and the long-term evolutionary outcomes of a finite stochastic population.

**Figure 3:**
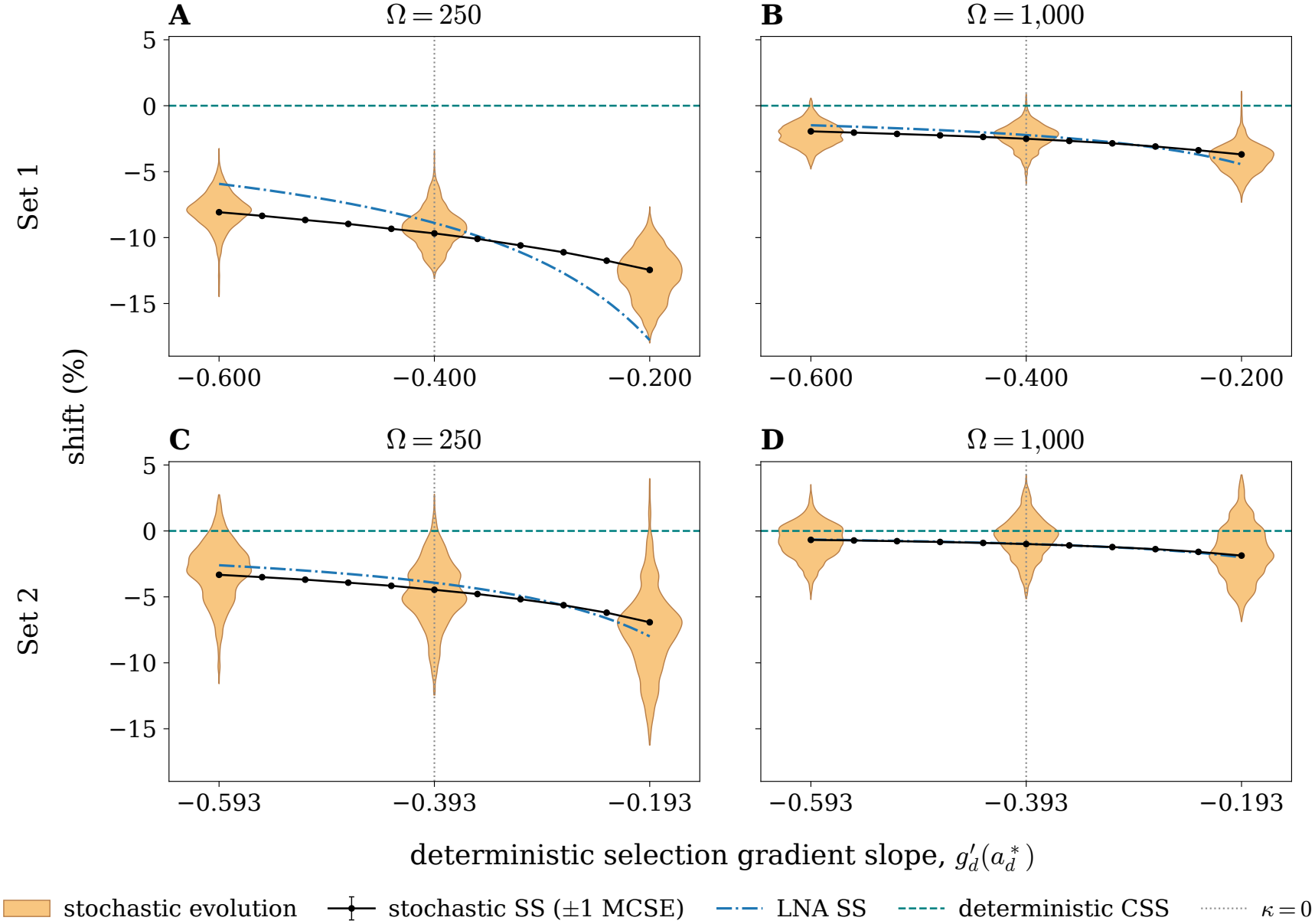
Percentage shift in the singular strategy for the consumption rate as a function of the deterministic selection gradient slope and system size (Ω) in the two parameter sets described in Table S2, with the modified mortality trade-off. The slope of the selection gradient is varied using the mortality trade-off parameter *κ* ∈ [− 0.1, 0.1]. At Ω = 250 in Set 1 (A), the LNA overestimates the reduction where the selection gradient is shallowest and underestimates the reduction when the selection gradient is steepest. Curves and violin plots as described in Fig. 2.

To assess the accuracy of our method across a broader range of parameters, we conducted a parameter sweep using Latin hypercube sampling at four different system sizes (Fig. 4; see *Supplementary Material* for a full description of the parameter sweep). The LNA predicted both positive and negative shifts in the singular strategy depending on the model parameters but matched the direction of the numerically derived stochastic singular strategy in 100% of 5,791 cases across the four system sizes when the Monte Carlo interval for the shift excluded zero, and 98.3% (6,724/6,840) across all point estimates (Table S4). Furthermore, the LNA closely matched the magnitude of the shift in most cases, with the median absolute difference between the predicted and numerically estimated singular strategies decreasing from 0.0201% of the deterministic singular strategy at Ω = 100 to 0.0036% at Ω = 1, 000.

**Figure 4:**
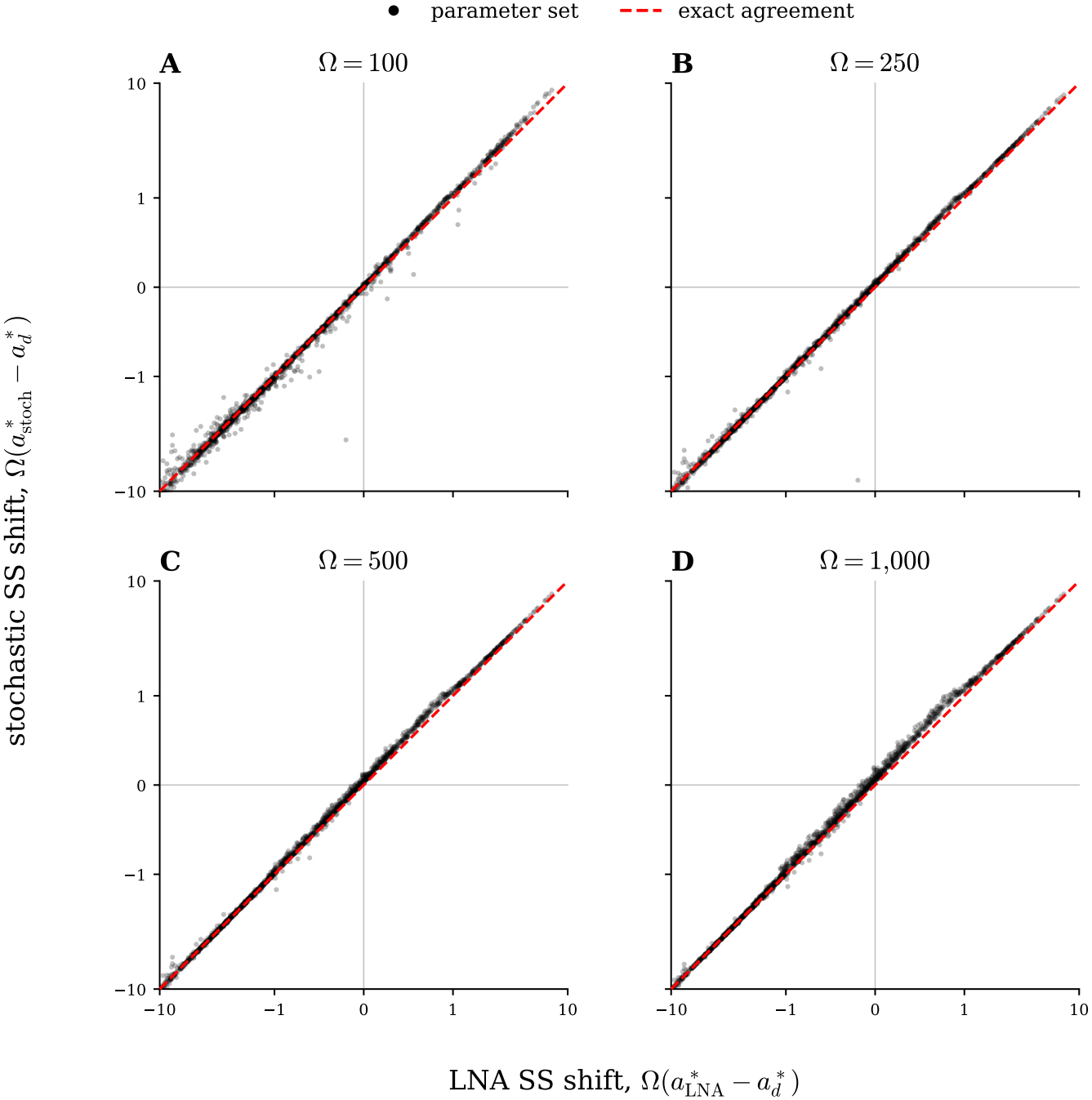
Predicted and simulated shifts in the consumption rate *a* as the ecological parameters vary. Each point represents one of the same 1,710 parameter sets at (A) Ω = 100, (B) Ω = 250, (C) Ω = 500, and (D) Ω = 1,000. The horizontal axis gives the signed shift predicted by equation (37), and the vertical axis gives the signed shift estimated from the conditional mutant growth gradient. Both shifts are measured relative to the deterministic singular strategy 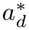 and multiplied by Ω for comparison. The red dashed line indicates exact agreement. Both axes are linear between −1 and 1 and logarithmic beyond this interval. Full details of the parameter sweep are given in the *Supplementary Material*.

## Discussion

We have shown how a linear noise approximation (LNA) of stochastic ecological dynamics can predict shifts in evolutionary singular strategies caused by demographic stochasticity. By accounting for both the covariance–curvature contribution and the effect of a shifted mean ecological environment on mutant growth, our approach not only yields analytical predictions for the direction and approximate magnitude of these shifts, but also provides insights into the specific causes of those shifts. In particular, our LNA shows that, all else being equal, relatively small stochastic corrections can produce substantial shifts in the singular strategy when the system size is small or when the deterministic selection gradient is shallow. Furthermore, the contributions of the covariance structure of resident ecological fluctuations and the displacement of the stationary resident mean to selection depend on how the curvature and ecological sensitivity of mutant growth vary with mutant phenotype, and may reinforce or oppose one another.

LNAs are widely used to characterise stochastic population dynamics, including noise-induced oscillations and the covariance structure of ecological fluctuations (McKane and Newman 2005; Boland et al. 2008; Truman-Williams and Minas 2026). We have shown how applying LNAs to evolutionary dynamics can reveal the fundamental mechanisms that cause evolutionary outcomes to differ in stochastic systems. Our analysis demonstrates how the combination of the covariance obtained from the LNA with an approximation to the stationary mean displacement can predict changes in the mutant growth exponent and evolutionary singular strategies. Given the underlying demographic event structure and mutant growth function, these predictions can be obtained by solving a Lyapunov equation, without requiring stochastic evolutionary simulations.

Our findings complement previous studies demonstrating that demographic stochasticity can alter evolutionary outcomes through its effects on ecological dynamics (Read and Keeling 2007; Constable et al. 2016; DeLong and Cressler 2023; Bhat and Guttal 2025). In particular, DeLong and Cressler (2023) showed that stochastic changes in mean population abundance can shift evolutionary attractors away from deterministic predictions. Our approach identifies an additional mechanism beyond the shift in mean ecological conditions, whereby fluctuations around the deterministic equilibrium can alter conditional mutant growth through the nonlinear dependence of mutant growth on the resident environment. Our framework therefore provides an analytical means of relating the covariance structure of resident ecological fluctuations and the nonlinear dependence of mutant growth on ecological conditions to changes in selection.

While our approach can give accurate predictions for stochastic shifts, it has limitations. First, the LNA assumes that ecological fluctuations remain sufficiently close to a stable deterministic equilibrium for a local Gaussian approximation to be appropriate. Its accuracy may therefore deteriorate in smaller populations or when ecological dynamics are weakly stable, allowing fluctuations to diverge far from the deterministic equilibrium. Second, we neglect higher-order corrections to resident moments and higher-order terms in the expansion of mutant growth, which may become important as fluctuations increase. Third, our LNA does not consider structured mutant populations, such as models with multiple infection stages or age classes. In such systems, invasion fitness is determined by the top Lyapunov exponent of a time-varying matrix describing mutant population growth (Metz et al. 1992; Benaïm and Schreiber 2009; Roth and Schreiber 2014). Unlike the scalar case considered here, this exponent cannot generally be obtained by averaging instantaneous mutant growth rates, making analytical approximations more challenging (Ferriere and Gatto 1995). Finally, our analysis isolates the effects of stochastic resident ecological dynamics on conditional mutant growth and the selection gradient, without explicitly accounting for stochastic mutant establishment or fixation (Parsons et al. 2018). These mechanisms are not mutually exclusive and may jointly influence evolutionary outcomes in finite populations.

Overall, our LNA-based method demonstrates how the statistical properties of demographic fluctuations can be used to predict changes in evolutionary singular strategies that are not captured by deterministic models. This approach provides a tractable framework for investigating when and how demographic stochasticity alters evolutionary predictions. Although our study is primarily methodological, the consumer–resource example has an important biological implication: demographic stochasticity can produce predictably larger shifts in evolutionary outcomes in smaller populations or in systems where the deterministic singular strategy is weakly attracting. This highlights that the evolutionary consequences of demographic stochasticity extend beyond random genetic drift, as stochastic fluctuations in ecological dynamics can systematically modify selection and lead to evolutionary outcomes that differ from deterministic predictions.

## Acknowledgments

The authors thank Ailene MacPherson for helpful discussions on the manuscript. The authors used GPT-6.0-6.2 Sol and Astra (OpenAI) to assist with manuscript editing, code development, and parameter exploration. All scientific content, analyses, and code were reviewed and verified by the authors, who take full responsibility for the work.

## Data Accessibility

Source code for the simulations and numerical analysis can be found at: https://github.com/jamienordio/Nordio_Tupper_Ashby_LNA_ecoevo_2026

## Author contributions

JN: Methodology, formal analysis, software, writing – original draft, writing – review and editing. PT: Methodology, writing – original draft, writing – review and editing. BA: Conceptualization, writing – original draft, writing – review and editing.

