## Supplementary Material for "Predicting evolutionary shifts driven by demographic stochasticity"

### Predicting evolutionary shifts driven by demographic stochasticity: Supplementary Material

[1] *Department of Mathematics, Simon Fraser University, Burnaby, BC, Canada*
[*] *Corresponding author: bashby@sfu.ca*


#### S1 Linear noise approximation

The full details of the linear noise approximation can be found in van Kampen (2007). Starting from equation (21), taking expectations on both sides and using the fact that $\mathbf{X} - \mathbf{x}^*(z) = \Omega^{-1/2}\boldsymbol{\xi}(t)$, we obtain

$$
\begin{aligned}
\mathbb{E}[q(\mathbf{X}; z, z_m)] \approx {} & \mathbb{E}[q(\mathbf{x}^*(z); z, z_m)] + \Omega^{-1/2} \nabla_{\mathbf{x}} q(\mathbf{x}^*(z); z, z_m)^\top \mathbb{E}[\boldsymbol{\xi}(t)] \\
& + \frac{1}{2} \Omega^{-1} \mathbb{E}[\boldsymbol{\xi}(t)^\top H_q(\mathbf{x}^*(z); z, z_m) \boldsymbol{\xi}(t)].
\end{aligned}
\tag{S1}
$$

The first term is the deterministic invasion fitness as defined in equation (3),

$$
\mathbb{E}[q(\mathbf{x}^*(z); z, z_m)] = q(\mathbf{x}^*(z); z, z_m) = \lambda_d(z_m, z). \tag{S2}
$$

The second term contains an unknown quantity $\mathbb{E}[\boldsymbol{\xi}(t)]$. Taking the expectation of the stochastic resident dynamics in equation (6), we obtain

$$
\frac{d}{dt} \mathbb{E}[\mathbf{X}(t)] = \mathbb{E}[f(\mathbf{X}(t); z)], \tag{S3}
$$

where the Itô stochastic integral has vanishing expectation,

$$
\mathbb{E}\left[ \int_0^t G(\mathbf{X}(s); z) \, d\mathbf{W}(s) \right] = 0. \tag{S4}
$$

Then, at stationarity, the mean is constant so that

$$
\frac{d}{dt} \mathbb{E}[\mathbf{X}(t)] = 0 \quad \implies \quad \mathbb{E}[f(\mathbf{X}(t); z)] = 0. \tag{S5}
$$

This represents a local approximation to the long-lived regime near $\mathbf{x}^*(z)$ before extinction. Component-wise, we expand $f$ in a Taylor expansion about the equilibrium $\mathbf{x}^*(z)$

$$
f_i(\mathbf{X}(t)) \approx f_i(\mathbf{x}^*(z)) + \nabla_x f_i(\mathbf{x}^*(z))^\top (\mathbf{X} - \mathbf{x}^*(z)) + \frac{1}{2} (\mathbf{X} - \mathbf{x}^*(z))^\top H_{f_i}(\mathbf{x}^*(z); z) (\mathbf{X} - \mathbf{x}^*(z)). \tag{S6}
$$

Since $\mathbf{x}^*(z)$ is an equilibrium point, the first term vanishes. Taking the expectations of both sides and using the fact that $\mathbf{X} - \mathbf{x}^*(z) = \Omega^{-1/2}\boldsymbol{\xi}(t)$, we obtain

$$
0 \approx \Omega^{-1/2} \nabla_x f_i(\mathbf{x}^*(z))^\top \mathbb{E}[\boldsymbol{\xi}(t)] + \frac{1}{2\Omega} \mathbb{E}[\boldsymbol{\xi}(t)^\top H_{f_i}(\mathbf{x}^*(z); z) \boldsymbol{\xi}(t)]. \tag{S7}
$$

Rearranging the above, we obtain the expression

$$J^*\mathbb{E}[\boldsymbol{\xi}(t)] \approx -\frac{1}{2\sqrt{\Omega}} \begin{pmatrix} \mathbb{E}[\boldsymbol{\xi}(t)^\top H_{f_1}(\mathbf{x}^*(z); z)\boldsymbol{\xi}(t)] \\ \vdots \\ \mathbb{E}[\boldsymbol{\xi}(t)^\top H_{f_n}(\mathbf{x}^*(z); z)\boldsymbol{\xi}(t)] \end{pmatrix}. \tag{S8}$$

We let $b_i(z) = \mathrm{Tr}[H_{f_i}(\mathbf{x}^*(z); z)\Sigma(z)] \approx \mathbb{E}[\boldsymbol{\xi}(t)^\top H_{f_i}(\mathbf{x}^*(z); z)\boldsymbol{\xi}(t)]$ and, assuming $J^*$ is invertible, we obtain the following

$$\mathbb{E}[\boldsymbol{\xi}(t)] \approx -\frac{1}{2\sqrt{\Omega}}(J^*)^{-1}\mathbf{b}(z). \tag{S9}$$

Now that we have an expression for the expectation of $\boldsymbol{\xi}(t)$, we can take the expectation of equation (13) and write

$$\mathbb{E}[\mathbf{X}(t)] - \mathbf{x}^*(z) \approx -\frac{\mathbf{m}(z)}{2\Omega}. \tag{S10}$$

The expectation of the full rescaled fluctuations $\boldsymbol{\xi}(t)$ is of order $\mathcal{O}(\Omega^{-1/2})$. The exact second-moment identity is

$$\mathbb{E}\big[\boldsymbol{\xi}(t)\boldsymbol{\xi}(t)^\top\big] = \mathrm{Cov}(\boldsymbol{\xi}(t)) + \mathbb{E}[\boldsymbol{\xi}(t)]\mathbb{E}[\boldsymbol{\xi}(t)]^\top. \tag{S11}$$

The matrix $\Sigma(z)$ is the stationary covariance of the leading-order Ornstein–Uhlenbeck approximation, so the linear noise approximation gives $\mathrm{Cov}(\boldsymbol{\xi}(t)) = \Sigma(z) + o(1)$. Since $\mathbb{E}[\boldsymbol{\xi}(t)]\mathbb{E}[\boldsymbol{\xi}(t)]^\top = \mathcal{O}(\Omega^{-1})$, we obtain

$$\mathbb{E}\big[\boldsymbol{\xi}(t)\boldsymbol{\xi}(t)^\top\big] \approx \Sigma(z), \tag{S12}$$

which gives the leading-order approximation in equation (17). Lastly, the third term in equation (S1) is simply

$$\mathbb{E}[\boldsymbol{\xi}(t)^\top H_q(\mathbf{x}^*(z); z, z_m)\boldsymbol{\xi}(t)] \approx \mathrm{Tr}[H_q(\mathbf{x}^*(z); z, z_m)\Sigma(z)]. \tag{S13}$$

Combining equations (S2), (S9), and (S13) we obtain the expression for the stochastic mutant growth exponent given by equation (22) and expression for the conditional mutant growth gradient given by equation (23) of the main text. For brevity, let

$$A(z) = \mathrm{Tr}\left[\left.\frac{\partial H_q(\mathbf{x}^*(z); z, z_m)}{\partial z_m}\right|_{z_m=z} \Sigma(z)\right] - \left.\frac{\partial \nabla_x q(\mathbf{x}^*(z); z, z_m)^\top}{\partial z_m}\right|_{z_m=z} (J^*)^{-1}\mathbf{b}(z) \tag{S14}$$

To obtain equation (24), we assume that a stochastic singular strategy $z_s^*$ is close to $z_d^*$ and satisfies $g_s(z_s^*) = 0$, then

$$g_s(z_s^*) = 0 \quad \Longrightarrow \quad 0 \approx g_d(z_s^*) + \frac{1}{2\Omega}A(z_s^*). \tag{S15}$$

We then substitute $z_s^* = z_d^* + \Delta z^*$ to obtain

$$g_d(z_d^* + \Delta z^*) + \frac{1}{2\Omega}A(z_d^* + \Delta z^*) \approx 0. \tag{S16}$$

Now linearizing about the deterministic singular strategy $z_d^*$, we obtain

$$g_d(z_d^*) + g_d'(z_d^*)\Delta z^* + \frac{1}{2\Omega}A(z_d^*) + \frac{1}{2\Omega}A'(z_d^*)\Delta z^* \approx 0, \tag{S17}$$

where $g_d(z_d^*) = 0$ and $\frac{1}{2\Omega}A'(z_d^*)\Delta z^*$ is of order $\mathcal{O}(\Omega^{-2})$, so that

$$\Delta z^* \approx -\frac{1}{2\Omega}\frac{A(z_d^*)}{g_d'(z_d^*)}. \tag{S18}$$

### S2 Consumer-resource model

#### S2.1 Deterministic system

The equilibria for the deterministic consumer-resource model governed by equations (25)–(26) are

$$(0,0), \quad (K,0), \quad (R^*, C^*), \tag{S19}$$

where the coexistence equilibrium $(R^*, C^*)$ is given by

$$R^* = \sqrt{\frac{d(a)}{a(e - hd(a))}}, \quad C^* = \frac{erR^*}{d(a)} \left(1 - \frac{R^*}{K}\right). \tag{S20}$$

This equilibrium is positive when

$$e > hd(a), \quad K > R^*. \tag{S21}$$

The associated Jacobian matrix of the system is given by

$$J(R, C; a) = \begin{pmatrix} r(1 - 2R/K) - F_R(R; a)C & -F(R; a) \\ eF_R(R; a)C & eF(R; a) - d(a) \end{pmatrix}, \tag{S22}$$

where

$$F_R(R; a) = \frac{2aR}{(1 + ahR^2)^2}.$$

At the coexistence equilibrium, the Jacobian matrix becomes

$$J(R^*, C^*; a) = \begin{pmatrix} \frac{r}{e} \left[2hd(1 - R^*/K) - e\right] & -F(R^*; a) \\ eF_R(R^*; a)C^* & 0 \end{pmatrix}. \tag{S23}$$

The determinant is given by

$$\Delta = eF(R^*; a)F_R(R^*; a)C^* > 0, \tag{S24}$$

and its trace is given by

$$\tau = \frac{r}{e} \left[2hd(1 - R^*/K) - e\right]. \tag{S25}$$

Thus the coexistence equilibrium is locally asymptotically stable for $\tau < 0$, unstable for $\tau > 0$, and a stable focus when

$$\tau < 0, \quad \tau^2 < 4\Delta.$$

We now consider the invasion of a rare mutant with trait $a_m \approx a$. The mutant dynamics are given by

$$\frac{dC_m}{dt} = eF(R^*(a); a_m)C_m - d(a_m)C_m, \tag{S26}$$

where the resident population is assumed to be at its ecological equilibrium for trait $a$. The deterministic invasion fitness and selection gradient are given by equations (30) and (31), respectively. To find the deterministic singular strategy $a_d^*$, we set the selection gradient to zero and solve for $a_d^*$:

$$g_d(a_d^*) = 0 \quad \Longrightarrow \quad a_d^* = \sqrt{\frac{\sqrt{e^2 + 8ehd_0} - e - 2hd_0}{2hc}}. \tag{S27}$$

This is the unique positive deterministic singular strategy and it exists when $e > hd_0$, and the ecological equilibrium at that trait must also satisfy (S21) and the stability condition following (S25). To determine convergence stability, we need to check if $g_d'(a_d^*) < 0$, where the derivative is taken with respect to the resident trait $a$. Using

$$R^*(a)^2 = \frac{d(a)}{a[e - hd(a)]}, \quad d(a) = d_0 + ca^2, \tag{S28}$$

we can rewrite the selection gradient as

$$g_d(a) = \frac{d_0 - ca^2 - \frac{h}{e}(d_0 + ca^2)^2}{a}. \tag{S29}$$

Let the numerator be $\psi(a)$. Since $g_d(a_d^*) = 0$, by definition, we have that $\psi(a_d^*) = 0$, so

$$g_d'(a_d^*) = \frac{\psi'(a_d^*)}{a_d^*}. \tag{S30}$$

But

$$\psi'(a) = -2ca \left[ 1 + \frac{2h}{e}(d_0 + ca^2) \right] < 0, \tag{S31}$$

since all parameters are positive. Therefore we have that

$$g_d'(a_d^*) < 0. \tag{S32}$$

Hence, the singular strategy $a_d^*$ is convergence stable. We now show that the singular strategy $a_d^*$ is evolutionarily stable. We differentiate the invasion fitness twice with respect to the mutant trait $a_m$, keeping the resident trait $a$ and the resource equilibrium fixed:

$$\frac{\partial^2 \lambda_d(a_m, a)}{\partial a_m^2} = -\frac{2ehR^*(a)^4}{(1 + a_m h R^*(a)^2)^3} - 2c. \tag{S33}$$

Consequently,

$$\left. \frac{\partial^2 \lambda_d(a_m, a)}{\partial a_m^2} \right|_{a_m = a = a_d^*} < 0. \tag{S34}$$

Hence, the singular strategy $a_d^*$ is also evolutionarily stable. Since the singular strategy $a_d^*$ is convergence stable and evolutionarily stable, it is a continuously stable strategy (CSS).

#### S2.2 Stochastic differential equations

To formulate an analogous stochastic model, we follow the steps outlined in Allen (2010). Let $N_R$ and $N_C$ denote nonnegative integer-valued population counts, and define the corresponding densities by $R = N_R/\Omega$ and $C = N_C/\Omega$, where $\Omega$ is a fixed system-size scaling parameter. Below is an event table for the consumer-resource model with probabilities of associated changes over a small time interval $\Delta t$.

| Event | $(\Delta N_R, \Delta N_C)$ | Probability, $p_i$ |
| --- | --- | --- |
| Resource birth | $(1, 0)$ | $\Omega r R \Delta t$ |
| Density-dependent resource loss | $(-1, 0)$ | $\Omega r R^2 / K \Delta t$ |
| Resource consumption | $(-1, 0)$ | $\Omega F(R; a) C \Delta t$ |
| Consumer birth | $(0, 1)$ | $\Omega e F(R; a) C \Delta t$ |
| Consumer death | $(0, -1)$ | $\Omega d(a) C \Delta t$ |

Table S1: Elementary events for the consumer–resource model. Population counts and densities are related by $N_R = \Omega R$ and $N_C = \Omega C$, where $\Omega$ is the system-size parameter. Resource consumption and consumer birth are modelled as separate events.

We let $X = (R, C)^\top$ and $\Delta X = X_{t+\Delta t} - X_t$ for brevity. We want the expectation and covariance of the population increments, conditional on the current state. The expectation vector and covariance matrix, to order $\Delta t$, are then

$$\mathbb{E}[\Delta X] = \begin{pmatrix} rR(1 - R/K) - F(R; a)C \\ eF(R; a)C - d(a)C \end{pmatrix} \Delta t = f(X)\Delta t \tag{S35}$$

$$\Sigma(\Delta X) = \frac{1}{\Omega} \begin{pmatrix} rR + \frac{rR^2}{K} + F(R; a)C & 0 \\ 0 & eF(R; a)C + d(a)C \end{pmatrix} \Delta t = \frac{1}{\Omega} B(X)\Delta t. \tag{S36}$$

The corresponding Itô stochastic differential equations are therefore given by

$$dX_t = f(X_t)\, dt + \frac{1}{\sqrt{\Omega}} G(X_t)\, dW_t, \tag{S37}$$

where the diffusion matrix $G$ must satisfy

$$G(X)G(X)^\top = B(X),$$

and we find that

$$G(R, C) = \begin{pmatrix} \sqrt{rR} & -\sqrt{rR^2/K} & -\sqrt{F(R; a)C} & 0 & 0 \\ 0 & 0 & 0 & \sqrt{eF(R; a)C} & -\sqrt{d(a)C} \end{pmatrix}.$$

The stochastic differential equations for the consumer-resource model are given in equations (28)–(29).

#### S2.3 Mean correction

For brevity, write $R^* = R^*(a)$, $C^* = C^*(a)$, $F_R = F_R(R^*(a); a)$, and $F_{RR} = F_{RR}(R^*(a); a)$. Let $\Sigma(a)$ denote the stationary covariance matrix of the leading linear noise fluctuations produced by $\xi$ in the consumer–resource model. Using equation (19) we have that

$$\mathbf{m}(a) = [J^*(a)]^{-1}\mathbf{b}(a), \tag{S38}$$

and so we write $\mathbf{m}(a) = (m_R(a), m_C(a))^\top$. Then the consumer drift is

$$f_2(R, C; a) = (eF(R; a) - d(a))C. \tag{S39}$$

Its Hessian with respect to $(R, C)$, evaluated at the coexistence equilibrium, is

$$H_{f_2}(R^*, C^*; a) = \begin{pmatrix} eC^*F_{RR} & eF_R \\ eF_R & 0 \end{pmatrix}. \tag{S40}$$

Consequently, the second component of $\mathbf{b}(a)$ is

$$b_2(a) = \mathrm{Tr}[H_{f_2}(R^*, C^*; a)\Sigma(a)] = eC^*F_{RR}\Sigma_{11}(a) + 2eF_R\Sigma_{12}(a). \tag{S41}$$

At coexistence, $eF(R^*; a) = d(a)$, so the second row of $J^*(a)$ is $(eF_RC^*, 0)$. The second component of $J^*(a)\mathbf{m}(a) = \mathbf{b}(a)$ therefore gives

$$eF_RC^*m_R(a) = b_2(a). \tag{S42}$$

Now solving for $m_R(a)$ yields

$$m_R(a) = \frac{F_{RR}(R^*(a); a)}{F_R(R^*(a); a)}\Sigma_{11}(a) + \frac{2\Sigma_{12}(a)}{C^*(a)}. \tag{S43}$$

The corresponding leading displacement of the mean resource density is

$$\mathbb{E}[R] - R^*(a) \approx -\frac{m_R(a)}{2\Omega}. \tag{S44}$$

#### S2.4 Functional response derivatives

Define $u(a) = ah(R^*(a))^2$. The resource derivatives of the functional response, evaluated at the resident equilibrium, are

$$F_R(R^*(a); a) = \frac{2aR^*(a)}{(1 + u(a))^2}, \quad F_{RR}(R^*(a); a) = \frac{2a(1 - 3u(a))}{(1 + u(a))^3}. \tag{S45}$$

To obtain $\Phi(a)$ and $\Psi(a)$, we differentiate $F_R(R^*(a); a_m)$ and $F_{RR}(R^*(a); a_m)$ with respect to $a_m$, holding the resident environment $R^*(a)$ fixed, and then set $a_m = a$. This gives

$$\Phi(a) = \frac{2R^*(a)(1 - u(a))}{(1 + u(a))^3}, \quad \Psi(a) = \frac{2(1 - 8u(a) + 3u(a)^2)}{(1 + u(a))^4}. \tag{S46}$$

#### S2.5 Stochastic singular strategy

The stochastic singular strategy (SS) is computed using the asymptotic mutant growth exponent in equation (32),

$$\lambda_s(a_m, a) = e\mathbb{E}[F(R; a_m)] - d(a_m), \tag{S47}$$

for a resident trait $a$. Differentiation with respect to the mutant trait $a_m$ and setting $a_m = a$ gives

$$g_s(a) = e\mathbb{E}\left[\frac{R^2}{(1 + ahR^2)^2}\right] - 2ca. \tag{S48}$$

We use this stochastic growth gradient to compute the stochastic singular strategy. First, we initialize the monomorphic resident at $(R^*(a), C^*(a))$ using the deterministic coexistence equilibrium given by equation (S20). We then simulate the stochastic consumer–resource model given by equations (28)–(29). From the $N$ sampled resource densities along a single trajectory, we estimate the conditional mutant growth gradient as

$$\hat{g}_s(a) = \frac{1}{N} \sum_{k=1}^{N} \left[\frac{eR_k^2}{(1 + ahR_k^2)^2}\right] - 2ca. \tag{S49}$$

For each parameter set in Table S2 and in S2.7, we simulated 24 independent monomorphic resident trajectories at each system size and trial value of $a$ using Euler–Maruyama with time step $10^{-3}$. Each trajectory ran for 3,000 ecological time units. We discarded the first 500 time units and used the remaining $N = 2.5 \times 10^6$ resource observations to compute the estimator in equation (S49) for each trajectory. We then averaged these 24 estimates, using the same random increments across trial traits, system sizes and parameter sets. A preliminary root estimate from a single trajectory, computed with absolute tolerance $2 \times 10^{-4}$, guided the search for a bracket. When this preliminary estimate was unavailable, we used the LNA prediction to guide the search. We used Brent's method with absolute tolerance $10^{-6}$ to locate the positive-to-negative crossing of the averaged gradient, refining the root further when necessary. We first attempted to locate the root using all 24 trajectories. When this was unsuccessful, we sought a bracket for which at least 11 trajectories remained positive and finite, preferring larger numbers of complete trajectories. We retained the set of trajectories throughout the accepted root search and the estimation of Monte Carlo uncertainty.

#### S2.6 Evolutionary simulations

To conduct the evolutionary simulations shown in Figs. 1-3, we represent consumer phenotypes using $M = 121$ equally spaced trait classes on the interval $[0.8, 2.8]$. We denote the trait values by $a_j$, where $j = 0, \ldots, M - 1$, and write $C_j(t)$ for the density of consumers with trait $a_j$ at time $t$. Between mutation events, the multi-trait deterministic ecological dynamics are given by

| Parameter | Symbol | Set 1 value | Set 2 value |
| --- | --- | --- | --- |
| Resource intrinsic growth rate | $r$ | 7.0 | 4.16 |
| Resource carrying capacity | $K$ | 55.0 | 55.0 |
| Conversion efficiency | $e$ | 0.8 | 0.84 |
| Handling time | $h$ | 0.5 | 0.5 |
| Baseline consumer mortality | $d_0$ | 0.6 | 0.6 |
| Mortality trade-off coefficient | $c$ | 0.1 | 0.1 |
| System-size parameter | $\Omega$ | $\{250, 500, 1000\}$ | $\{250, 500, 1000\}$ |

Table S2: Parameter sets used for the consumer–resource simulations in Figs. 1–3. These parameters were chosen to illustrate the effects of stochasticity near a weakly damped coexistence equilibrium.

$$
\begin{aligned}
\frac{dR}{dt} &= rR\left(1 - \frac{R}{K}\right) - \sum_{j=0}^{M-1} F(R; a_j)C_j, \\
\frac{dC_j}{dt} &= [eF(R; a_j) - d(a_j)]C_j,
\end{aligned}
$$

and the multi-trait stochastic ecological dynamics are

$$
\begin{aligned}
dR_t &= \left[rR_t\left(1 - \frac{R_t}{K}\right) - \sum_{j=0}^{M-1} F(R_t; a_j)C_{j,t}\right] dt + \sqrt{\frac{rR_t}{\Omega}}dW_R^b - \sqrt{\frac{rR_t^2}{K\Omega}}dW_R^l - \sum_{j=0}^{M-1}\sqrt{\frac{F(R_t; a_j)C_{j,t}}{\Omega}}dW_j^p, \\
dC_{j,t} &= [eF(R_t; a_j) - d(a_j)]C_{j,t}\,dt + \sqrt{\frac{eF(R_t; a_j)C_{j,t}}{\Omega}}dW_j^b - \sqrt{\frac{d(a_j)C_{j,t}}{\Omega}}dW_j^d.
\end{aligned}
$$

All Brownian motions are mutually independent and correspond to resource birth $W_R^b$, resource loss $W_R^l$, resource consumption by consumer class $j$ $W_j^p$, consumer birth in class $j$ $W_j^b$, and consumer death in class $j$ $W_j^d$. Initially, all consumers have trait $a_{\text{init}} = 0.80$ and all other trait classes have zero density. The resource and consumer densities start at the corresponding monomorphic coexistence equilibrium given by equation (S20),

$$
R(0) = R^*(a_0), \qquad C_j(0) = \begin{cases} C^*(a_0), & \text{if } a_j = a_{\text{init}}, \\ 0, & \text{otherwise.} \end{cases} \tag{S50}
$$

Between mutation events, we integrate the deterministic ecological equations using LSODA with relative tolerance $10^{-7}$ and absolute tolerance $10^{-9}$. For the stochastic ecological equations, we use the Euler–Maruyama method with time step $\Delta t = 10^{-3}$. In both cases, mutations occur every $T = 5$ ecological time units, and each mutation transfers a fraction $f = 0.15$ of the parent class's density to the chosen neighbouring class. We repeat the following procedure for 30,000 mutation events:

- Evolve the ecology for $T$ time units.
- Compute the total consumer density $C_{\text{tot}} = \sum_k C_k$. If $C_{\text{tot}} = 0$, stop simulation. Otherwise, set $C_j = 0$ for every class with $C_j/C_{\text{tot}} < 10^{-4}$. Recompute the total consumer density and stop if no consumers remain.
- Record the abundance-weighted mean trait $\bar{a}(t) = \frac{\sum_j a_j C_j(t)}{\sum_j C_j(t)}$.
- Choose a parent class $j$ with probability $C_j/\sum_k C_k$.
- Choose the neighbouring trait class to the left or right with equal probability, or the available neighbour at a boundary.

- Transfer a fraction $f$ of the parent's density to that neighbour.

Specifically, if $k$ is the chosen neighbouring class and $m = fC_j$, the mutation update is

$$C_j \leftarrow C_j - m, \quad C_k \leftarrow C_k + m, \tag{S51}$$

conserving total consumer density. A neighbouring class can receive this transfer even if it is already occupied.

We used the same pooled estimate of the stochastic singular strategy in Figs. 1–2 at $\Omega = 250$, 500 and 1,000. For the curve in Fig. 2, we computed the pooled root at 43 system sizes between 100 and 20,000. The error bars show one approximate Monte Carlo standard error on either side of the root, obtained by dividing the standard error of the 24 pathwise gradients by the absolute local slope of the pooled gradient. The LNA curve adds the first-order shift in equation (37) to $a_d^*$. At each of the three system sizes used for evolutionary simulation, the violin plot shows a Gaussian kernel density estimate of the population mean trait $\bar{a}(t)$ over the final 18,000 mutation events of one trajectory. Wider regions indicate mean trait values near which that population spent more time. For the simulations in Fig. 3, we used the modified mortality trade-off $d(a) = d_0 + ca^2 + \kappa(a - a_d^*)^2$, with evolutionary simulations conducted at $\kappa = -0.1, 0, 0.1$. The numerical estimates of the stochastic singular strategy were obtained using the procedure in Section S2.5, with the additional term $-2\kappa(a - a_d^*)$ in equations (S48) and (S49).

#### S2.7 Sensitivity analysis

##### S2.7.1 Parameter sampling

We generated 2,048 parameter sets using Latin hypercube sampling over the intervals in Table S3. We sampled the conversion efficiency $e$ on a linear scale and the remaining parameters on logarithmic scales.

| Parameter | Symbol | Interval | Sampling scale |
| --- | --- | --- | --- |
| Resource intrinsic growth rate | $r$ | $[1, 10]$ | Logarithmic |
| Resource carrying capacity | $K$ | $[3, 60]$ | Logarithmic |
| Conversion efficiency | $e$ | $[0.25, 0.95]$ | Linear |
| Handling time | $h$ | $[0.02, 0.60]$ | Logarithmic |
| Baseline consumer mortality | $d_0$ | $[0.40, 1.50]$ | Logarithmic |
| Mortality trade-off coefficient | $c$ | $[0.04, 0.40]$ | Logarithmic |

Table S3: Parameter ranges used in the sensitivity analysis.

For each parameter set sampled, we computed the deterministic singular strategy $a_d^*$ from equation (S27) and evaluated the coexistence equilibrium given by equation (S20). Of the 2,048 parameter sets, 80 had no positive singular strategy, 32 had no positive coexistence equilibrium at $a_d^*$, and 183 had an unstable coexistence equilibrium at $a_d^*$. The remaining 1,753 parameter sets satisfied the assumptions required to evaluate the LNA at the deterministic singular strategy.

##### S2.7.2 Estimating the shift in the singular strategy

For each of the eligible parameter sets, we evaluated the first-order shift given by equation (37) at $a_d^*$ to obtain the LNA prediction, $a_{\mathrm{LNA}}^*$, for $\Omega = 100, 250, 500$, and 1,000. We estimated the stochastic singular strategy, $a_{\mathrm{stoch}}^*$, using the procedure described in Section S2.5, with 24 independent monomorphic resident trajectories and the mortality trade-off with $\kappa = 0$. Since the deterministic singular strategies varied considerably across the sampled parameter sets, we extended the trait search interval where necessary to include trial traits up to 65% on either side of $a_d^*$.

To quantify Monte Carlo uncertainty in the estimated stochastic singular strategy, we evaluated the gradient in equation (S49) along each retained trajectory at the estimated root. Let $n$ denote the number of retained trajectories, $s_g$ the sample standard deviation of their gradient estimates, and $\hat{g}'_s(a^*_{\text{stoch}})$ the slope of the averaged gradient at the estimated root. We approximated the Monte Carlo standard error of the root by

$$\text{MCSE}(a^*_{\text{stoch}}) = \frac{s_g}{\sqrt{n}\,|\,\hat{g}'_s(a^*_{\text{stoch}})\,|}. \tag{S52}$$

We estimated the slope using a centered finite difference with an initial step size of $10^{-3}$, reducing the step size when necessary. We used a Student $t$ critical value with $n - 1$ degrees of freedom to obtain a pointwise 95% Monte Carlo interval conditional on the final bracket and the trajectories retained. We first estimated the root at $\Omega = 100$ and proceeded to the other three system sizes when this estimate was available. Of the 1,753 eligible parameter sets, 43 did not yield a stochastic singular strategy satisfying the numerical criteria described in Section S2.5 at $\Omega = 100$. We obtained a stochastic singular strategy at all four system sizes for the remaining 1,710 parameter sets. Of these, 1,618 yielded estimates using all 24 trajectories at every system size, while the remaining 92 required between 11 and 23 trajectories at $\Omega = 100$. The four panels of Figure 4 therefore compare the same parameter sets. Although the LNA prediction could guide the initial bracket search, every accepted stochastic singular strategy was required to satisfy the simulated gradient root criterion. Agreement with the LNA prediction was not a criterion for inclusion in the comparison.

##### S2.7.3 Direction and magnitude of the shift

Across the 1,710 retained parameter sets, equation (37) predicted a shift towards lower consumption rates for 1,246 sets and towards higher consumption rates for 464. Both directions were also observed in the resident simulations. At $\Omega = 100$, the Monte Carlo interval for the shift excluded zero for 1,565 parameter sets, with 1,172 shifts towards lower consumption rates and 393 towards higher consumption rates. The LNA correctly predicted the direction of the shift for all 1,565 of these parameter sets. Across all 1,710 point estimates, the corresponding agreement was 99.1% (Table S4).

| | Agreement in direction | | Median error |
|---:|:---:|:---:|:---:|
| $\Omega$ | All estimates | Interval excludes zero | (% of $a^*_d$) |
| 100 | 1,695/1,710 | 1,565/1,565 | 0.0201 |
| 250 | 1,687/1,710 | 1,495/1,495 | 0.0078 |
| 500 | 1,678/1,710 | 1,422/1,422 | 0.0052 |
| 1,000 | 1,664/1,710 | 1,309/1,309 | 0.0036 |

Table S4: Agreement between the first-order LNA prediction and the stochastic singular strategy estimated from resident simulations. Both shifts are measured relative to $a^*_d$. The third column includes only parameter sets for which the pointwise 95% Monte Carlo interval for the shift excluded zero. The final column gives the median of $100|a^*_{\text{stoch}} - a^*_{\text{LNA}}|/a^*_d$ across all 1,710 sets.

In Figure 4 we multiply both shifts by $\Omega$ so that the first-order prediction for a given parameter set has the same horizontal coordinate in each panel. On the original trait scale, the median absolute difference between the two estimates decreased from 0.0201% of $a^*_d$ at $\Omega = 100$ to 0.0036% at $\Omega = 1{,}000$. At larger system sizes, fewer shifts could be distinguished from zero. Across all four system sizes, the LNA correctly predicted the direction of every shift for which the Monte Carlo interval excluded zero. Despite this strong agreement in direction, the LNA substantially overestimated the magnitude of the shift for some parameter sets with weakly stable coexistence equilibria.

We repeated the comparison for the 1,615 parameter sets for which all 24 resident trajectories remained positive and finite at every simulated trial trait and system size. Agreement in direction was similar, ranging from 1,602 of 1,615 sets at $\Omega = 100$ to 1,569 of 1,615 at $\Omega = 1{,}000$. As a further numerical check, we selected six of the 1,753 eligible sets at random and repeated the calculations at $\Omega = 100$ and 1,000 with the time step halved, both time windows doubled, and new random increments. All six parameter sets yielded estimates that differed by less than 0.078% of $a_d^*$, and their pointwise 95% Monte Carlo intervals overlapped in every case.
